# Haplotype network-based clustering uncovers spatially structured Arcellinida assemblages beyond hydrographic boundaries

**DOI:** 10.64898/2026.12.13.773681

**Authors:** Carmen Soler-Zamora, María Martínez-Ríos, Nura ElKhouri-Vidarte, Ángel García-Bodelón, Enrique Lara

## Abstract

Understanding the relative importance of dispersal limitation and environmental filtering in shaping microbial biodiversity remains a central question in biogeography. Here, we investigated diversity, community composition and spatial connectivity networks of Arcellinida across 351 sediment samples from 126 freshwater localities distributed throughout the Guadiana and Segura catchments (southern Spain). Diversity was characterized using an eDNA metabarcoding approach targeting the mitochondrial COI marker, and network-based analyses were used to translates haplotype relationships into locality-level measures of genetic connectivity.

Community differentiation was overwhelmingly driven by species turnover rather than nestedness (βSIM > 0.98), indicating that differences among localities arose primarily through species replacement. Although community composition differed significantly between catchments, catchment identity explained only a small proportion of variation. In contrast, haplotype network-based clustering revealed significant spatial genetic structure, with several clusters exhibiting spatial autocorrelation while extending across both catchments. Environmental variables, particularly growing season length, forest cover and livestock pressure, were significantly associated with community composition, although their effects were generally modest.

Overall, our results indicate that Arcellinida biogeography is shaped by the joint action of environmental filtering, but also by dispersal limitation and historical contingency. Integrating network-based clustering and community analyses provides new insights into the processes underlying microbial biodiversity patterns in Mediterranean freshwater ecosystems.

## Introduction

Understanding the processes that determine the spatial distribution of biodiversity remains a central objective in ecology and evolution. For much of the 20^th^ century, it was assumed that microorganisms differed in that respect from plants and animals, as their presumed large population sizes, short generation times, and high dispersal capacity were thought to overcome the biogeographic barriers observed in larger organisms. This view was formalized in the influential paradigm *“everything is everywhere, but the environment selects”* (Baas-Becking, 1934). However, advances in molecular ecology, environmental DNA sequencing, and population genomics have increasingly challenged this assumption by revealing non-random spatial distributions, distance-decay relationships, and geographically structured genetic variation across a wide range of microbial taxa (Hanson et al., 2012; Martiny et al., 2006).

As evidence for microbial biogeographic patterns accumulated, the focus of the field gradually shifted from asking whether microorganisms are cosmopolitan or not to understanding the mechanisms that generate their distributions. Contemporary microbial biogeography views spatial patterns as shaped by dispersal, selection, drift, and diversification, whose relative importance varies. Recent work rejects the cosmopolitanism–endemicity dichotomy, favouring a process-based framework in which dispersal limitation, historical contingency, specialization, diversification, and environmental filtering act as complementary drivers (Fontaneto, 2011; Hanson et al., 2012; Martiny et al., 2006; Pinseel et al., 2024).

Empirical evidence supporting these mechanisms has increased substantially during the last decade. Global scale studies demonstrated that protist communities are structured across regional and continental gradients and that community similarity declines with geographic distance even after accounting for environmental variation (Bates et al., 2013;

Oliverio et al., 2020). Furthermore, historical processes similar to those described in plants and animals have been invoked to explain observed diversity patterns, such as, for instance, glaciations (González-Miguéns et al., 2026a; Singer et al., 2019), the aperture of the Suez Canal (S. Raposo et al., 2023) or the introduction of non-native plants in the Canary Islands (Aguilar et al., 2014). In marine environments, protists tended to exhibit more dynamic range expansions (González-Miguéns et al., 2026b) while keeping stronger local genetic structure (Martínez-Ríos et al., 2026). Together, these findings indicate that dispersal limitation and historical processes contribute, at different degrees, substantially to microbial biodiversity patterns.

Among protists, Arcellinida have emerged as one of the most informative model groups for investigating diversity patterns. These shelled protists have a conspicuous morphology, which facilitate their identification, making them central in the early 2000’s debate on microbe cosmopolitanism (Finlay et al., 2004; Mitchell and Meisterfeld, 2005; Smith and Wilkinson, 2007). Their pervasive presence and abundance across continental ecosystems make them particularly suitable for testing biogeographic hypotheses across multiple spatial scales (Heger et al., 2011). Several examples of Arcellinida species with potentially very restricted distributions have, by the way, been provided (Heger et al., 2011a; Pérez-Juárez et al., 2017; Qin et al., 2016). These particular cases (named “flagship species”, Foissner (1999) were used to showcase the potential of the group for geographically limited distributions, as their highly conspicuous morphology made their identification unmistakable. Recent single cell barcoding efforts showed a considerable amount of cryptic diversity in Arcellinida (Weiner et al., 2023); these cryptic species may also have spatially limited distributions (Singer et al., 2019), which suggests that this situation may be generalized to the whole clade.

In Arcellinida and other organisms, patterns in the composition and diversity of species are influenced by only four classes of process: selection, drift, speciation, and dispersal (Vellend et al., 2011). In other terms, dispersal limitation, historical contingency, and ecological specialization are the factors that potentially limit Arcellinida distribution. Isolation by distance and biogeographical barriers have been shown to limit Arcellinida range expansion. Modelling studies have also shown that Arcellinida wind dispersal was constrained by size (Wilkinson et al., 2012). In line, Bruni et al. (2024) demonstrated latitudinal dispersal limitation in the testate amoeba *Apodera vas* (Certes, 1889) Loeblich and Tappan (1961) . A typical biogeographical barrier known to limit species dispersal is the desert belt that follows the Cancer tropic (Smith et al., 2008). A consequence of this limited dispersal capacity is that historic events, such as the Quaternary climatic oscillations left a trace in the extant distribution of Arcellinida (González-Miguéns et al., 2026a; Singer et al., 2019). Finally, Arcellinida are well-known for their high ecological specialization, and many species have typically narrow niches; ecological filters constrain their spatial distribution (Singer et al., 2018). This peculiarity has promoted their widespread use as sensitive indicators of environmental health (Charqueño Celis et al., 2019; Escobar et al., 2008; Nasser et al., 2020; Patterson et al., 2013; Reinhardt et al., 1998; Roe et al., 2010). In a recent study from Mediterranean freshwater ecosystems, Soler-Zamora et al. (2026) identified land-use intensity as one of the strongest predictors of Arcellinida diversity, with human population density, agriculture, and eutrophication exerting substantial influence on community structure.

In this work, we aim at determining how dispersal and ecological filters influence extant patterns of Arcellinida diversity. For that purpose, we chose as a setting the catchments of two major rivers in Southern Spain, the Segura and the Guadiana, that are indirectly connected via the Tagus catchment by an aqueduct. We sampled sediment along 126 localities, spanning a total of 351 samples. We determined Arcellinida diversity in each of these samples, following an Arcellinida-specific eDNA protocol based on the variable mitochondrial marker COI (González-Miguéns et al., 2023). Using haplotype network analyses, we constructed locality-based clusters of Arcellinida populations to quantify how genetic diversity is spatially organized. This approach enables ecological and biogeographic hypotheses to be tested from a population genetics perspective, taking advantage of the infraspecific resolution of COI in Arcellinida (Useros et al., 2023). We hypothesized that limited dispersal generates a spatially structured network of Arcellinida populations sharing haplotypes. We further hypothesized that environmental filtering, particularly that associated with anthropogenic disturbance, also plays a key role in determining the distribution of these lineages following Soler-Zamora et al. (2026) findings. In particular, we determined if (1) Arcellinida populations exhibit spatial genetic structure, and if this structure follows catchments; (2) the haplotype network-based clusters are consistent with community-level differentiation, that is, whether the structure detected at the haplotype level is mirrored in community composition; and (3) if anthropogenic or other factors (*i.e.*, climatic) environmental factors explain differences among spatial connectivity clusters.

## Material and methods

### Sampling, molecular and environmental data

We investigated the distribution of Arcellinida across 351 samples from 126 localities distributed throughout Southern Spain (36–39°N, 1–8°W). Sampled localities were distributed into two rivers catchment, the Segura (which flows into the Mediterranean Sea) and the Guadiana (flowing towards the Atlantic). While the region has been heavily settled, the last century saw the development of a water way connecting the Segura to the Tagus catchments and, passing through the upper Guadiana catchment, including the National Park “Tablas de Daimiel”; the maximum volumes of water transferred into both catchments are regulated by law (Law 13/1987, Royal Decree-Law 8/1995). Furthermore, there are direct underground connections in the upper reaches of both catchment areas (Instituto Geológico y Minero de España, n.d.).

Environmental DNA (eDNA) was extracted and sequenced using the mitochondrial cytochrome c oxidase subunit I (COI) marker, with an Arcellinida-specific metabarcoding protocol (González-Miguéns et al., 2024). Sequences were processed bioinformatically to obtain Amplicon Sequence Variants (ASVs), considered as haplotypes. In order to approximate species, we subsequently clustered these ASVs into Operational Taxonomic Units (OTUs) using a 3 % dissimilarity threshold as explained in (Useros et al., 2023).

Sampling method, acquisition of molecular data (ASVs and OTUs), phylogenetic trees and the recollection of environmental variables can be found in Soler-Zamora et al. (2026) (Table S1).

### Alpha and beta diversity analysis

In order to analyse the Arcellinida diversity data and their correlations with the environmental variables, under R environment we used the package *phyloseq* (McMurdie and Holmes, 2013) as it allows to create an object with the phylogenetic tree and the abundance matrix incorporated.

Alpha diversity was calculated for each individual sample using the *microbiome* (Lahti and Shetty, 2018; v.1.34.0) and *picante* (Kembel et al., 2010; v.1.8.4) packages in R environment, including the following indices: Richness (Observed), number of unique OTUs; Shannon diversity, combining richness and evenness; Phylogenetic Diversity (PD), sum of branch lengths of the phylogenetic tree connecting present OTUs; Simpson’s Evenness, distribution of abundances; and Simpson’s Dominance, which computes the tendency of the community to concentrate read abundance on a few OTUs.

To eliminate the bias associated with sequencing depth, we calculated residuals from a linear model between each diversity index and the logarithm of total read counts. The resulting residuals were interpreted as “depth-corrected” diversity values: a positive residual indicates that the sample has greater diversity than expected given its sequencing depth.

Total beta diversity (SOR), turnover (SIM) and nestedness (SNE) were calculated for each catchment using the OTU presence-absence matrix, using *betapart* (Baselga and Orme, 2012; v.1.6.1) package. We used then a PERMANOVA (adonis2()) approach to test whether community composition differed significantly between catchments.

In the same way as before, we performed a PERMANOVA (adonis2()) approach to test whether community composition differed significantly between haplotype clusters, using only samples with a cluster associated and those clusters with at least 3 samples.

### Haplotype network-based clustering of localities and spatial structure

In order to quantify the spatial organization of the genetic diversity, we used a network-based approach that translates genetic relationships among haplotypes into connections between sampling localities, following Martínez-Ríos et al. (2026). For this purpose, we retained only informative OTUs, that is, represented by at least four unique sequences (after removing duplicates by ASV). These OTUs must contain at least one pair of sequences that showed ≥ 1 % of genetic divergence (K80; *ape* R package (Paradis and Schliep, 2019; v.5.8-1)). Moreover, at least one pair of sequences needed to have derived from sampling points that are distant from ≥ 1 m (Haversine; *geosphere* R package (Hijmans, 2026; v.1.6-8)). Then, for each informative OUT, we built a haplotype network, where each node represented a unique haplotype and edges connected haplotypes between them. Using the geographic information of these haplotypes, we transform the haplotype networks into locality-based networks. In these networks, nodes represented sampling localities, and edges connected localities containing either identical or distinct haplotypes linked in the original haplotype network. We distinguished two types of locality connections: “same” connections, when both localities shared the same haplotype, and “different” connections, when localities contained distinct but connected haplotypes in the network. OTUs with fewer than four haplotypes were excluded, as were those with more than 500 haplotypes, to limit computational cost. Connections were only retained between distinct localities.

To identify groups of localities with stronger genetic connections within than between groups, we estimated network modularity appling the Lovain algorithm (*igraph* R package (Csardi and Nepusz, 2006; v. 2.3.4)). Network edges were weighted in four different ways to represent the strength of locality-to-locality links using *igraph* R package (Csardi and Nepusz, 2006; v. 2.3.4): (i) number of connections (number of shared haplotypes), (ii) inverse genetic distance (1/d), (iii) linear scaling (1 - d / max d), and (iv) a radial basis function (RBF; exp(-d/σ)), with σ optimized to maximize modularity. Independent locality clusters were obtained for each weighting approach. Partitions obtained by the four weighting methods were compared using the Adjusted Rand Index (ARI) with *aricode* R package (Chiquet et al., 2026; v.1.1.0), which measures agreement between two partitions independently of the number of clusters.

To assess whether genetically connected localities exhibited significant spatial clustering, we calculated Moran’s I for each cluster using *spdep* R package (Pebesma and Bivand, 2023; v.1.4-2). This index measures the spatial autocorrelation of cluster membership (presence or absence) using a spatial weights matrix based on the k nearest neighbours (k=5), indicating whether localities belonging to the same cluster tend to be geographically aggregated. These clusters reflect similarity in haplotype composition among localities. Because haplotype sharing can arise from shared ancestral polymorphism retained in large populations, and not only from ongoing gene flow, we interpret them as patterns of genetic similarity rather than as direct estimates of dispersal or connectivity.

### Environmental factor analysis

We selected 26 environmental variables representing climate, soil properties, water chemistry, and land use: Climate (T, bio2, bio5, bio11, bio14, bio18, hurs, lgd, pet, rsds, sfcWind); Soil (bdod, cec, cfvo, ocs, silt, soc); Water chemistry (PH, COND20, O2); Human disturbance (agric, ganad, denspob, pob); and Land use (Urban Agric, Natural open, Forest, Water related).

A Principal Component Analysis (PCA) was performed to explore the structure of environmental variables among sampled localities. Then we checked if the clusters of each method differ in their environmental profile using PERMANOVA. For each environmental variable, we tested whether it differed significantly between genetic clusters using Kruskal-Wallis, with FDR correction (Benjamini-Hochberg). Random Forest analysis (*randomForest* (Liaw and Wiener, 2002; v.4.7-1.2) package was used to identify the most important environmental variables for predicting membership in a cluster. Variable importance was measured using Mean Decrease Accuracy (MDA). Mean environmental profiles per cluster were calculated for the most relevant variables (selected by intersection of Kruskal-Wallis and Random Forest), visualized using heatmaps with *pheatmap* (Kolde, 2025; v.1.0.13) package.

### Variance partitioning analysis

To evaluate the relative contribution of genetic clusters and catchments to community structure, a variance partitioning analysis (varpart) was performed.

## Results

### Sampling localities alpha and beta diversity

Alpha diversity differed significantly among sampling localities only in richness and evenness indices (Table 1). Evenness showed the strongest differences (Kruskal-Wallis χ² = 9.302, p = 0.0023). Richness (χ² = 8.558, p = 0.0034) and PD (χ² = 4.441, p = 0.0351) also differed significantly among samples. Post-hoc comparisons also differed after Holm correction in evenness and richness (Evenness: p Holm = 0.0115, p Dunn = 0.0023, p Nemenyi = 0.0023; Richness: p Holm = 0.0138, p Dunn = 0.0034, p Nemenyi = 0.0034), but PD did not differ after Holm correction (PD: p Holm = 0.1053, p Dunn = 0.0351, p Nemenyi = 0.0351). In contrast, neither Shannon diversity nor Dominance differ significantly among samples (χ² = 1.382, p = 0.2397; χ² = 1.130, p = 0.2877).

**Table 1.**
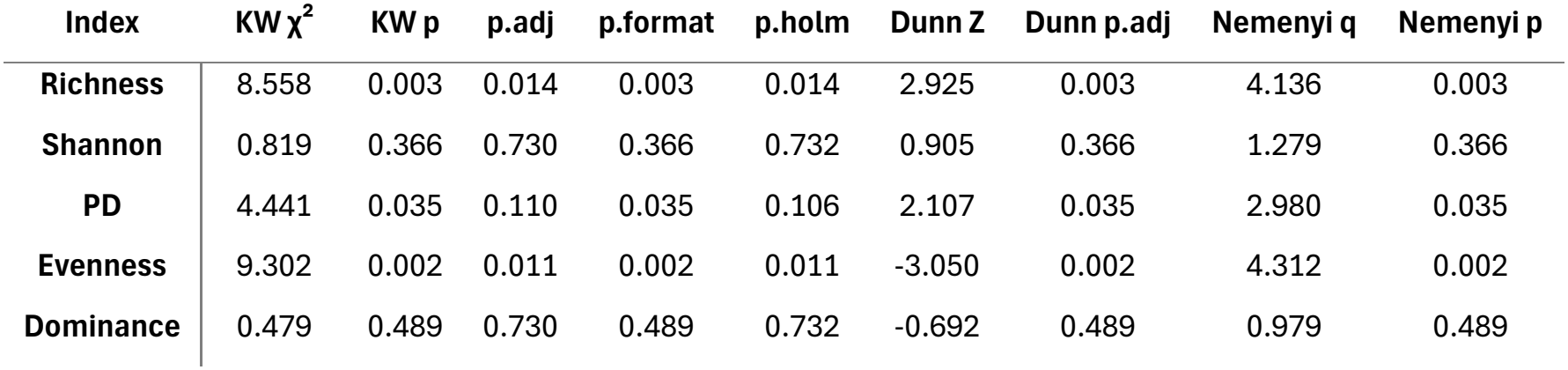
Comparison of alpha diversity metrics between the two catchments (Guadiana and Segura). Results of Kruskal-Wallis tests are shown for richness, Shannon diversity, Faith’s phylogenetic diversity (PD), evenness, and dominance. Pairwise differences were assessed using Dunn’s and Nemenyi’s post hoc tests, and p-values were adjusted using the Holm correction. Significant differences were detected for richness, phylogenetic diversity and evenness, whereas Shannon diversity and dominance did not differ between catchments.

Beta diversity showed a higher value in species turnover (Guadiana β.SIM = 0.994, β.SNE = 0.003; Segura β.SIM = 0.985, β.SNE = 0.006) resulting in a total beta diversity value of β.SOR = 0.997 and β.SOR = 0.991 for the Guadiana and Segura catchments respectively.

PERMANOVA based on unweighted UniFrac distances analysis between catchments showed significant differences, albeit with a low R^2^ (R^2^ = 0.0108; p = 0.006; p Guadiana = 0.005; p Segura = 0.008).

### Spatial structure of the genetic connectivity clusters

The connectivity network revealed a clear modular structure for 232 samples out of 114 localities, while the remaining sampled localities could not be connected to other localities based on the haplotype relationships identified. The Louvain algorithm identified groups of localities with stronger genetic connections within than between groups. The number of clusters varied among edge-weighting schemes: the inverse-distance weighting produced a highly fragmented partition with 22 clusters, whereas the RBF, linear, and connection-based approaches yielded more conservative partitions of 17, 11 and 9 clusters, respectively (Table 2). The four partitions showed moderate agreement (ARI = 0.33–0.65) and revealed broadly similar patterns, including significant spatial autocorrelation in comparable groups of localities and consistent differentiation of community composition. For clarity, subsequent graphical representations are based on the RBF clustering.

**Table 2.**
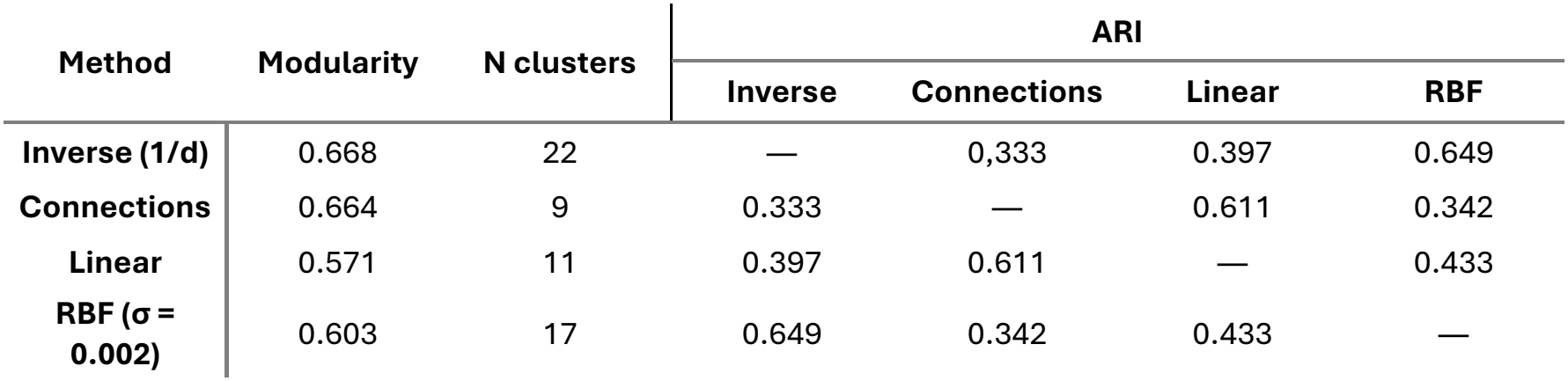
Performance and congruence of alternative network clustering approaches. For each method, modularity and the number of detected clusters are reported, together with pairwise Adjusted Rand Index (ARI) values comparing cluster assignments among methods. The RBF approach (σ = 0.002) showed high modularity and the greatest agreement with the inverse-distance clustering solution (ARI = 0.649), supporting its use for subsequent analyses.

Moran’s I analysis revealed significant spatial aggregation for several clusters under all four weighting schemes (Table S2), indicating that localities belonging to the same cluster tended to lie geographically closer to one another than expected under spatial randomness. The highest values were observed for Cluster 1 (I > 0.112, p < 0.0011, q FDR <0.002), Cluster 3 (I > 0.118, p < 0.002, q FDR < 0.002), and Cluster 5 (I > 0.214, p = 0, q FDR < 4e-08), with other additional clusters showing weaker but still significant spatial structure (Table 3).

**Table 3.**
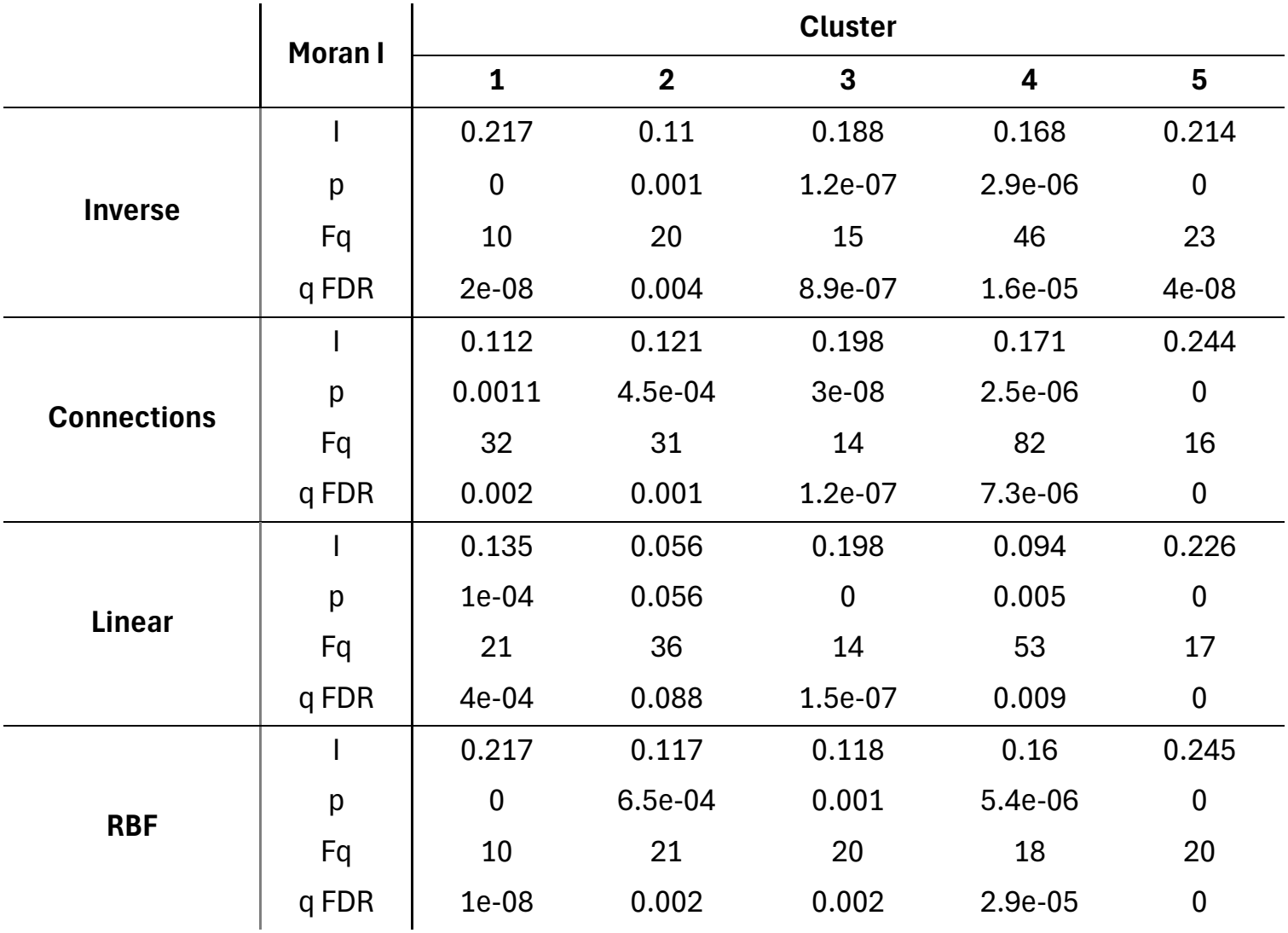
Spatial autocorrelation of the five most frequent genetic clusters identified by each edge-weighted schemes applied (inverse, number of connections, linear, and RBF). For each cluster, Moran’s I, associated p-value, cluster frequency (Fq), and false discovery rate-corrected significance (qFDR) are reported.

Notably, clusters were not confined to a single catchment, as several clusters contained localities from both the Guadiana and Segura catchments (Table 4).

**Table 4.**
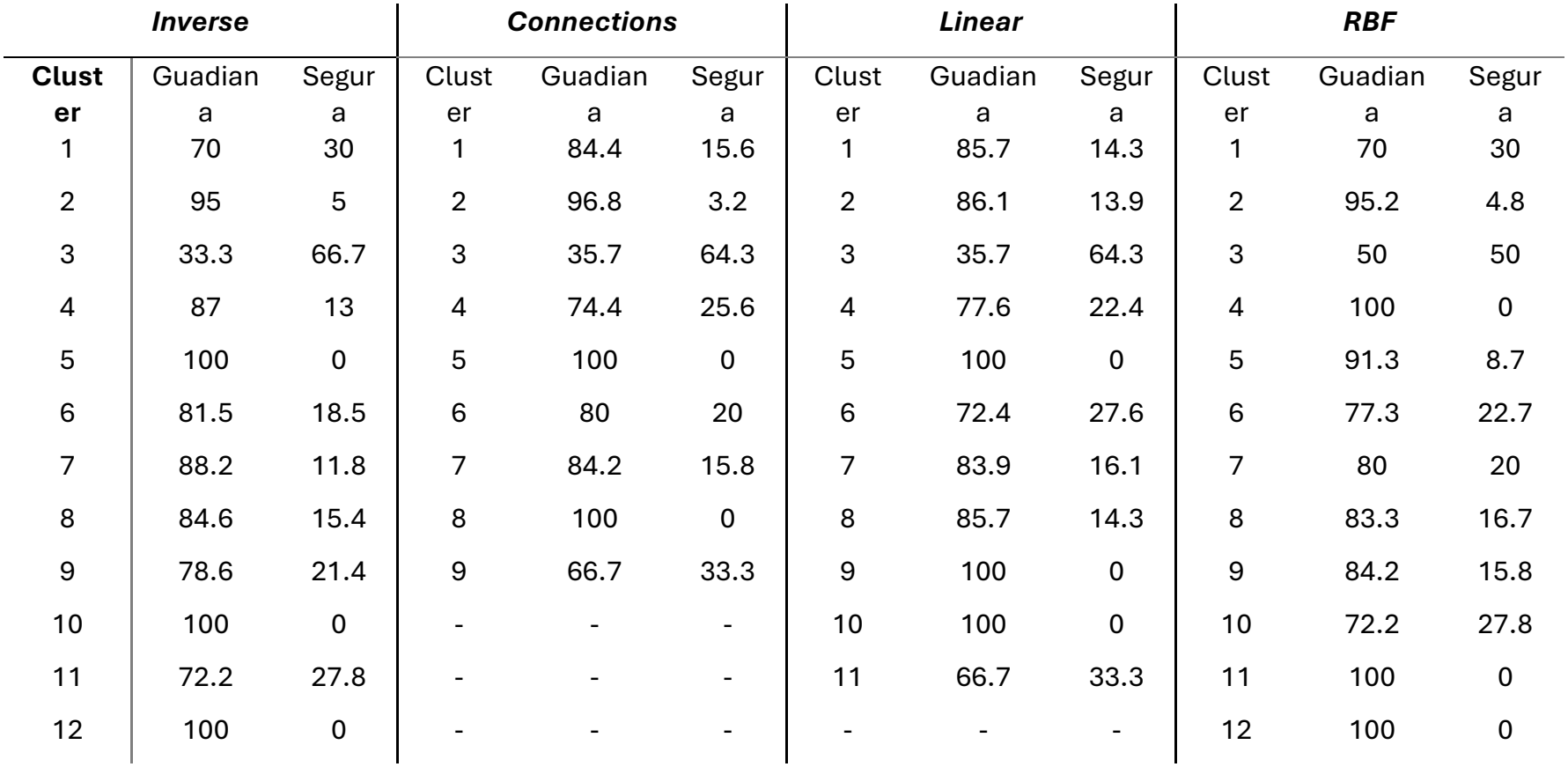
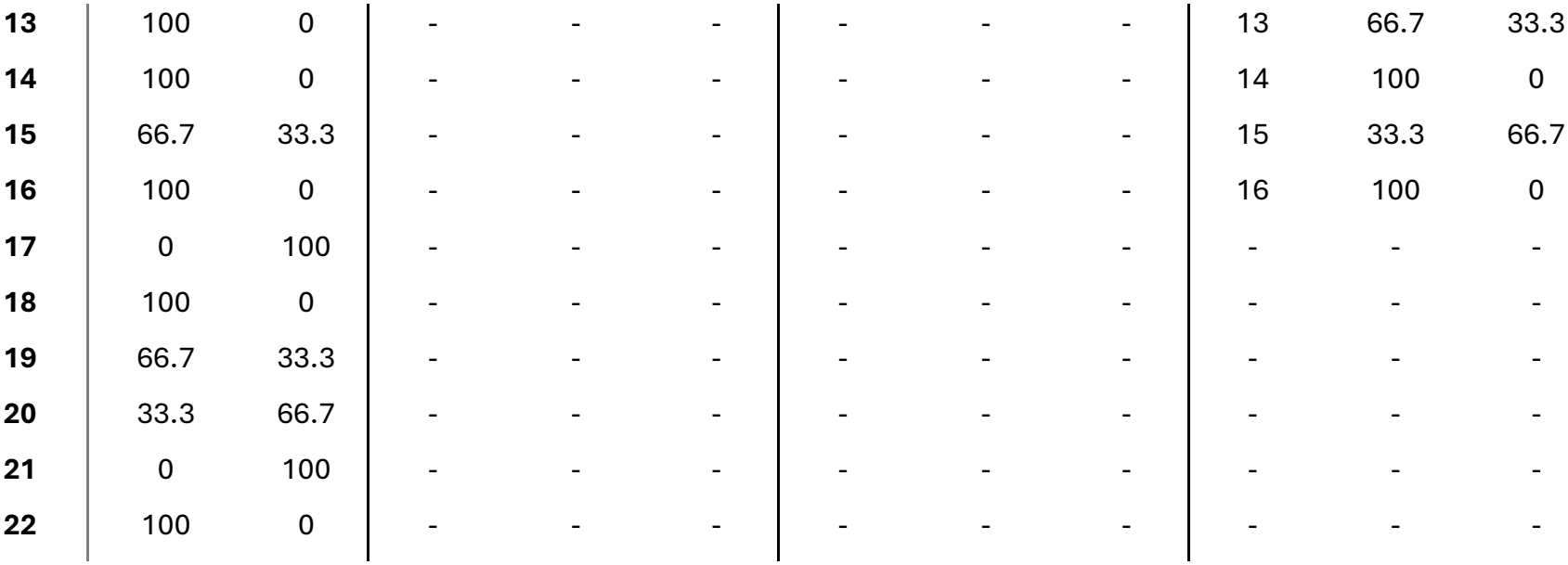
Distribution of clusters across the Guadiana and Segura catchments under the inverse-distance, connections, linear, and RBF clustering approaches. Values indicate the percentage of localities assigned to each cluster occurring within each catchment.

### Consistency between genetic connectivity clusters and community composition

PERMANOVA based on unweighted UniFrac distances confirmed that community composition differed significantly among clusters, but some fail after post hoc analysis (Table 5; Table S3). Because the clusters were derived from the haplotype composition of the same communities, this differentiation is expected and cannot be considered as an independent test of ecological differences. We therefore interpret it as a consistency check: it confirms that the haplotype-level structure used throughout this study is not an artefact of the network construction, but is mirrored in community-level composition.

**Table 5.**
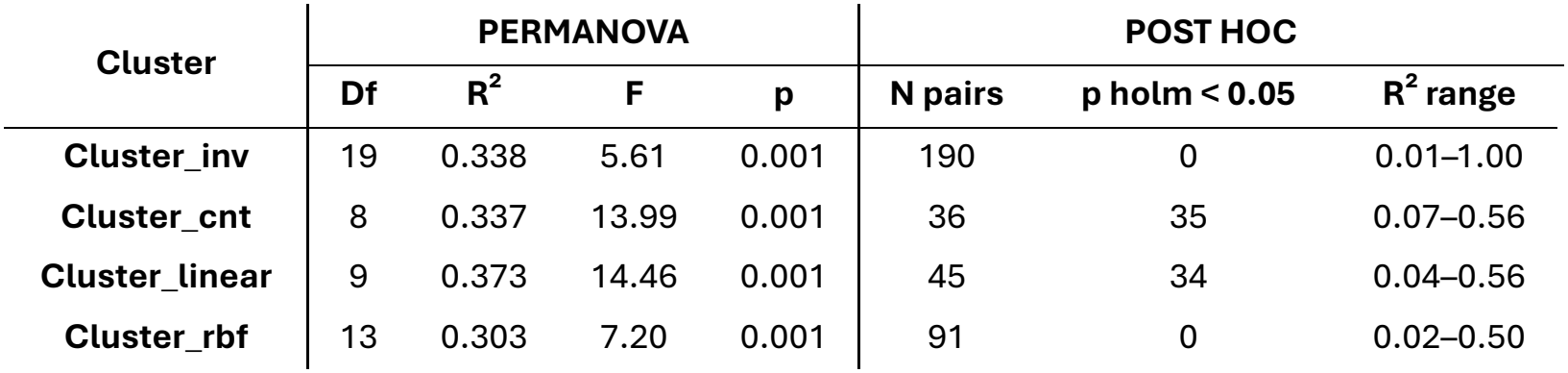
PERMANOVA and pairwise post hoc tests assessing genetic differentiation among clusters inferred using four clustering approaches.

### Environmental candidate drivers

To identify which environmental variables carry any signal on their own, we first fitted a separate univariate PERMANOVA for each of the 26 environmental, land-use, soil and water variables (unweighted UniFrac, n = 229 samples; Table 6; Table S4). Ten variables were significantly associated with phylogenetic beta diversity at p < 0.05, but all effect sizes were small (R² ≤ 0.018). The strongest signals came from land use (Urban.Agric: R² = 0.018, p = 0.002; Forest: R² = 0.013, p = 0.005), summer climate (lgd: R² = 0.013, p = 0.007; hurs: R² = 0.011, p = 0.010; sfcWind: R² = 0.012, p = 0.013; bio18: R² = 0.013, p = 0.014; pet: R² = 0.011, p = 0.022), soil texture and carbon (silt: R² = 0.012, p = 0.010; soc: R² = 0.010, p = 0.038) and livestock pressure (ganad: R² = 0.010, p = 0.019). In contrast, agric, bio5, bio14, pob, water physico-chemistry (PH, T, O2, COND20) and the remaining land-use categories (Natural.open, Water.related) were not significant.

**Table 6.**
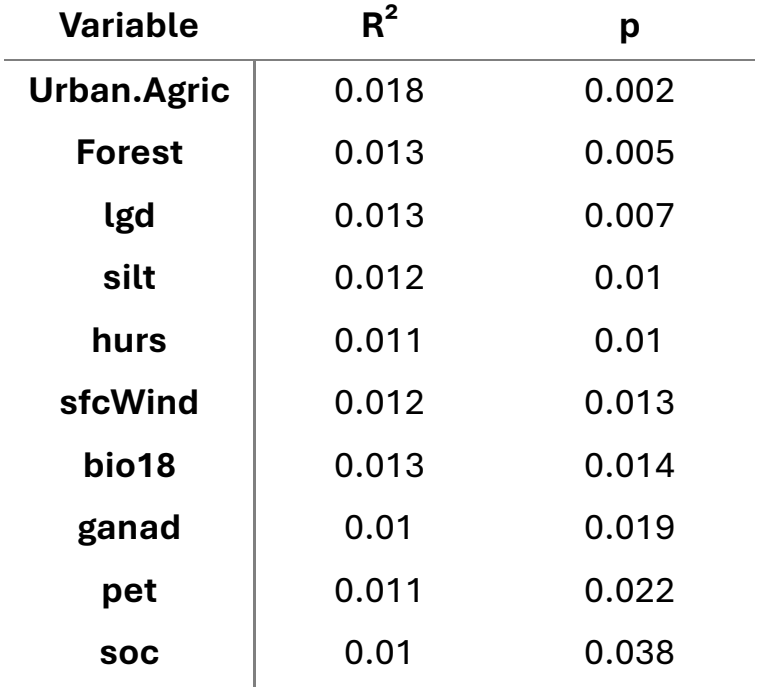
Environmental variables significantly associated with phylogenetic beta diversity based on univariate PERMANOVA analyses using unweighted UniFrac distances (p < 0.05).

We then fitted, for each cluster separately, a two-term model *dist_unifrac ∼ Cluster + variable* with *by = “margin“*, which estimates the marginal R² of the variable after accounting for cluster membership (Table 7). Only three variables retained a significant marginal effect after controlling for the cluster (p < 0.05), and they did so consistently across three or more of the four clusters (lgd: R² = 0.0065–0.0092, p = 0.010–0.039; Forest: R² = 0.0067–0.0070, p = 0.024–0.044; ganad; R² = 0.0062–0.0068, p = 0.024–0.048)

**Table 7.**
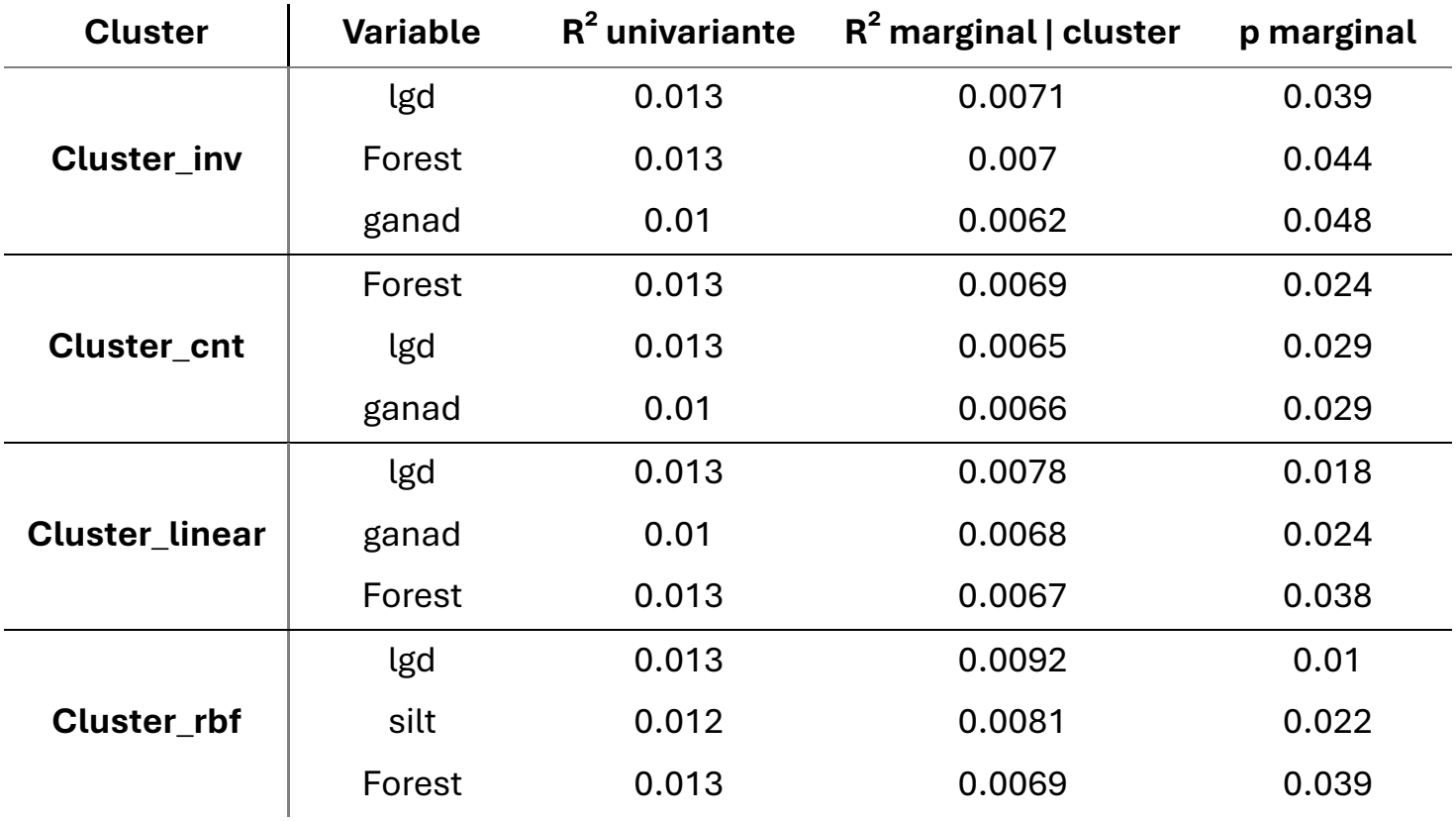
Environmental variables significantly associated with phylogenetic beta diversity after accounting for cluster membership, based on PERMANOVA analyses using unweighted UniFrac distances (p < 0.05).

To test whether any environmental variable retains an independent effect when competing with all the others simultaneously, we fitted a full multiple model *dist_unifrac ∼ Cluster + all significant environmental variables* with *by = “margin“* for each cluster (Table 8). Model R² ranged from 0.264 to 0.322. In this model, only the cluster term remained significant (marginal R² = 0.264–0.322; p = 0.001 in all four models). No environmental variable retained p < 0.05, the closest were hurs (marginal R² = 0.0059; p = 0.060 in Cluster_inv and 0.082 in Cluster_rbf).

**Table 8.**
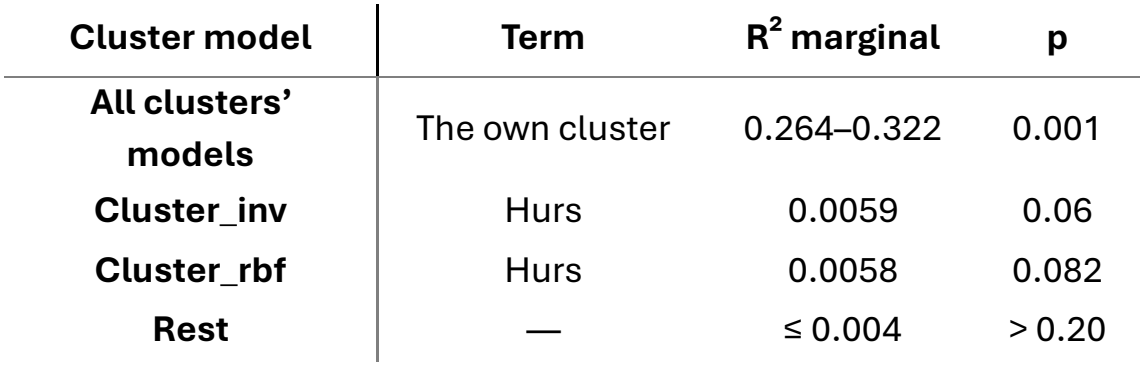
Marginal effects of cluster membership and environmental variables on phylogenetic beta diversity based on multiple PERMANOVA models using unweighted UniFrac distances.

### Variance partitioning analysis

To quantify the fractions of variation associated with environmental variables, catchment identity and haplotype sharing clusters, we performed variance partitioning analyses (Tables 9 and 10). Environmental predictors were included as a single block comprising the ten significant variables identified in the previous analyses.

**Table 9.**
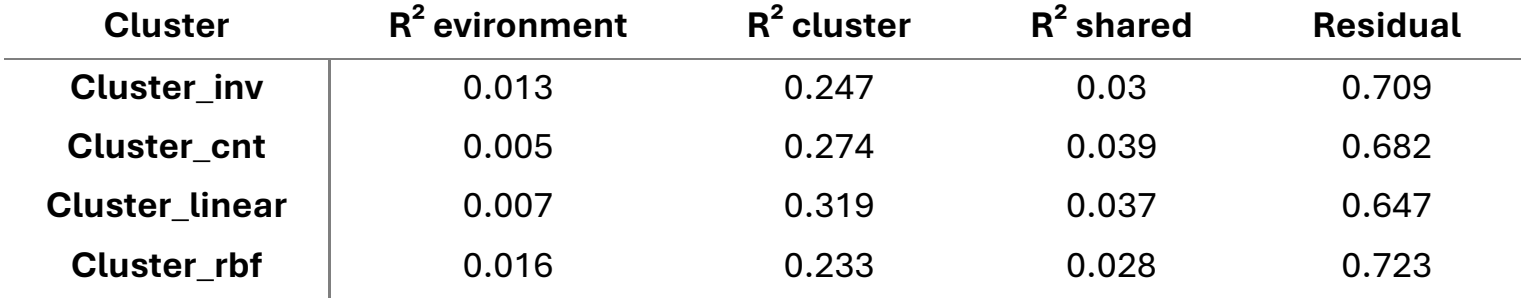
Variance partitioning of phylogenetic beta diversity between environmental variables and genetic clusters using unweighted UniFrac distances.

**Table 10.**
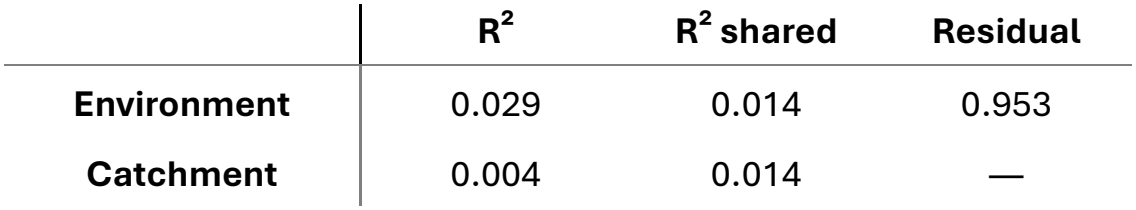
Variance partitioning of phylogenetic beta diversity between environmental variables and catchment identity using unweighted UniFrac distances.

When partitioning variation between environmental variables and genetic clusters, the exclusive fraction associated with cluster membership ranged from 23.3% to 31.9%, whereas the exclusive environmental fraction ranged from 0.5% to 1.6% (Table 9). The shared fraction ranged from 2.8% to 3.9%, and residual variation ranged from 64.7% to 72.3%.

When partitioning variation between environmental variables and catchment identity, the exclusive environmental fraction was 2.9%, the exclusive catchment fraction was 0.4%, and the shared fraction was 1.4% (Table 10). Residual variation was 95.3%.

## Discussion

### Catchment-scale patterns reveal weak geographic differentiation and strong species turnover

Understanding whether microbial diversity is structured primarily by dispersal limitation or environmental filtering remains a central question in microbial biogeography (Fontaneto, 2011; Hanson et al., 2012; Martiny et al., 2006). Across all sampled localities, Arcellinida communities from the Guadiana and Segura catchments differed significantly in composition, but the effect size was very small (PERMANOVA, R² = 0.014), indicating that catchment identity accounts for only a minor component of regional community variation. In contrast, variance partitioning showed that environmental variables explained a larger exclusive fraction of variation (2.9%) than catchment identity (0.4%), further suggesting that hydrographic boundaries alone provide limited explanatory power for community organization (Table 10).

At the same time, beta diversity was overwhelmingly dominated by turnover rather than nestedness. Communities therefore differed mainly through species replacement (βSIM = 0.985–0.994; βSNE = 0.003–0.006) rather than through simple gradients of species loss. This pattern suggests that local assemblages are assembled from different portions of the regional species pool and supports an important role for ecological sorting processes (Baselga, 2010; Cottenie, 2005; Leibold et al., 2004). Rather than representing impoverished subsets of richer communities, individual localities appear to harbour distinct combinations of taxa.

For Arcellinida, which are known to exhibit relatively narrow environmental tolerances and strong responses to habitat characteristics (Heger et al., 2011b; Singer et al., 2018), the predominance of turnover suggests that local environmental filters continuously reshuffle community composition across the landscape. Similar turnover-dominated patterns have been reported for protistan communities in other freshwater systems, where environmental heterogeneity promotes species replacement despite opportunities for dispersal (Logue et al., 2011; Oliverio et al., 2020; Soininen et al., 2018).

Together, these results indicate that Arcellinida communities are neither homogeneous across the landscape nor strongly segregated by catchment boundaries. Instead, community differentiation is dominated by species replacement occurring among environmentally heterogeneous habitats.

### Spatially structured populations beyond catchment boundaries

Although catchment identity explained little variation in community composition, analyses based on haplotype sharing uncovered a clearer spatial structure. Several locality clusters showed significant positive spatial autocorrelation (Moran’s I), indicating that localities grouped according to their haplotype similarity tended to be in geographically proximate localities (Table 3). Notably, clusters 1, 3 and 5 were spatially autocorrelated under multiple weighting schemes, revealing spatially structured assemblages whose distribution crosses catchment boundaries.

However, these clusters were not restricted to single catchments. Clusters frequently included localities from both the Guadiana and Segura catchments (Fig. 1; Table 4), suggesting that present-day hydrographic boundaries do not constitute major barriers to geographic distribution of haplotype diversity and, presumably, to gene flow. The coexistence of spatial structure and cross-catchment connectivity suggests that dispersal is neither unrestricted nor strongly constrained by river basin boundaries. Such situation may well derive from the connexion that exists between the Guadiana and Segura Basins via River Tagus; such connexion has permitted the spread of invasive fish species such as the bleak *Alburnus alburnus* (Linnaeus, 1758) (Andreu-Soler et al., 2004; Pérez-Bote et al., 2004).

**Figure 1.**
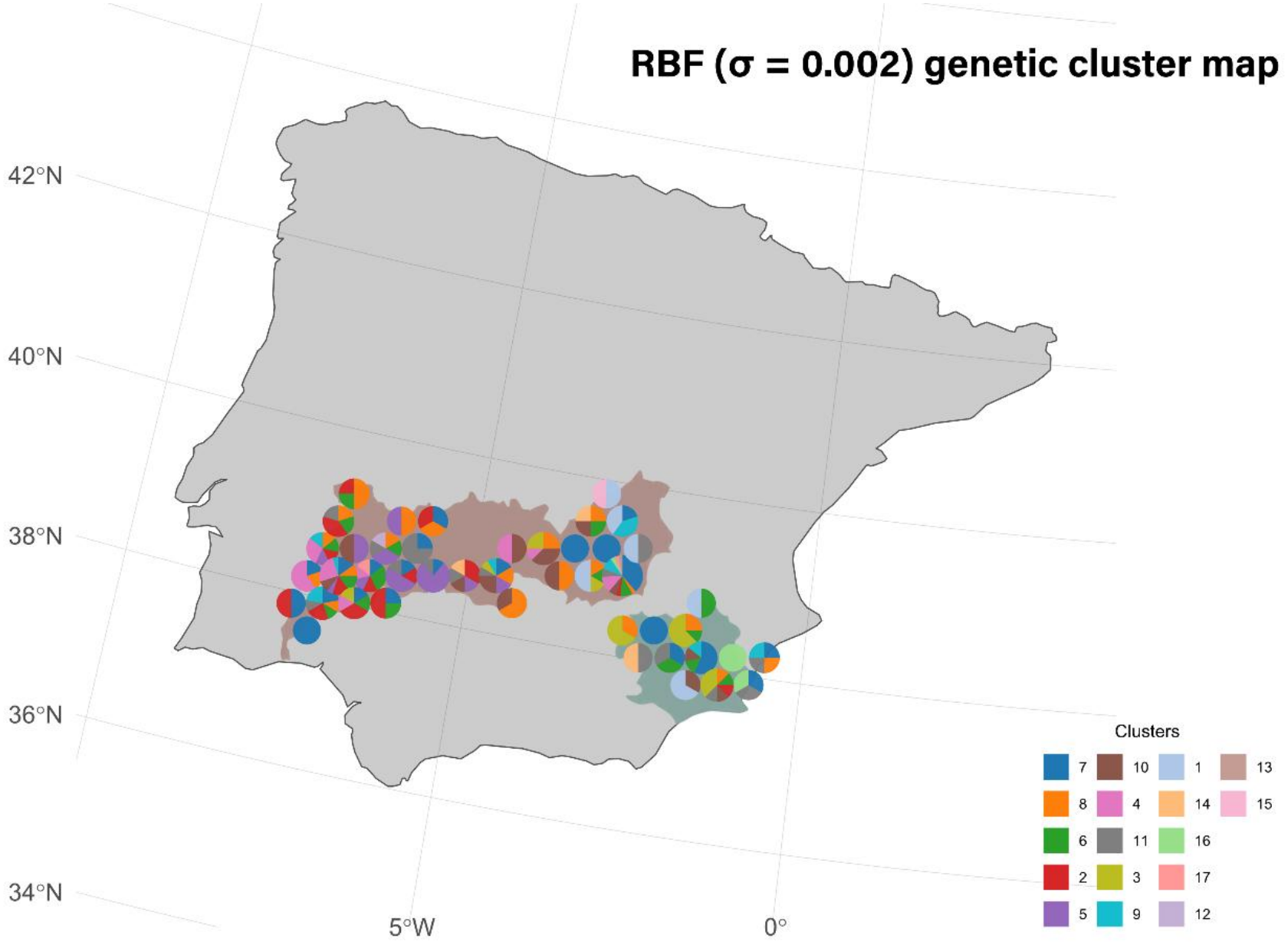
Spatial distribution of genetic connectivity clusters identified using the radial basis function RBF edge-weighting model (σ = 0.002). Pie charts represent sampling localities, with colours indicating the proportional membership of each cluster. Shaded polygons denote the two studied river catchments.

Importantly, this pattern emerged consistently across the four clustering approaches explored. Although subsequent visualizations focus on the RBF solution because its distance-decay assumptions are broadly compatible with the dispersal dynamics expected for passively dispersed microorganisms, the general conclusions were robust regardless of clustering method. Such consistency suggests that the detected spatial organization reflects underlying biological structure rather than methodological artefacts.

These findings are consistent with a growing body of evidence challenging the classical assumption that microbial organisms are effectively unrestricted by geography (Hanson et al., 2012; Martiny et al., 2006) even though they could show a local spatial structure. In Arcellinida, previous studies have documented geographically structured distributions, restricted dispersal and phylogeographic signatures associated with historical climatic processes (Bruni et al., 2024; González-Miguéns et al., 2026a; Singer et al., 2019). The patterns observed here support a similar interpretation, suggesting that dispersal limitation contributes to spatial organization even when hydrographic boundaries do not.

### Community composition differs among genetic connectivity clusters

When analyses were restricted to localities assigned to genetic connectivity clusters, community composition differed significantly among clusters irrespective of the clustering method employed (Table 5). In the RBF clustering, which is used here as the primary framework for visualization and interpretation, pairwise comparisons revealed high differentiation (high R² values) among multiple cluster combinations (Table S3), although these differences did not survive the stringent Holm correction for multiple testing (Table 5). This result should be read as a coherence check rather than as an independent finding: clusters were derived from the genetic structure of the system itself and should not be interpreted as independent environmental predictors. Clusters were defined from shared haplotypes of the same communities, therefore, some correspondence between the two levels is to be expected. What the analysis establishes is the direction of this correspondence: localities grouped by haplotype similarity are also similar in community composition, so the haplotype-level structure is biologically coherent rather than an artefact of marker choice or network construction. If the two levels had been decoupled, the clusters would have had little interpretive value for the rest of the study.

Most biogeographic studies of protists rely primarily on species occurrences, taxonomic composition or environmental associations (Bates et al., 2013; Finlay et al., 2004; Mitchell and Meisterfeld, 2005; Oliverio et al., 2020). By integrating intraspecific genetic data, our analyses connect community ecology with population-level genetic structure, providing a complementary perspective on biodiversity organization. Recent work has shown that substantial cryptic diversity exists within Arcellinida (Weiner et al., 2023), and our results suggest that considering intraspecific haplotypic structure may reveal spatial patterns that remain hidden when analyses are restricted to community composition alone.

### Environmental filtering acts on a spatially structured genetic landscape

Environmental variables were significantly associated with community composition, although their individual effects were generally modest. In univariate analyses, several climatic and land-use predictors were significant, including variables related to agricultural and urban cover, vegetation cover, humidity and growing-season characteristics (Table 6 and Table S4). These associations are consistent with previous studies identifying environmental conditions as major determinants of Arcellinida assemblages (Singer et al., 2018; Soler-Zamora et al., 2026).

After accounting for cluster structure, only a limited subset of predictors retained significant marginal effects. In particular, length of the favourable growing season (lgd), forest cover and livestock pressure consistently exhibited significant associations with community composition (Table 7 and 8). Although the amount of variation explained by each predictor remained relatively small, these variables plausibly reflect ecological processes that influence habitat stability, productivity and disturbance intensity in Mediterranean freshwater systems.

Variance-partitioning analyses provide further insight into the relationship between environment and connectivity. While environmental variables retained a small exclusive component, a larger fraction of variation was shared with connectivity structure than with catchment identity (Tables 9 and 10). This result suggests that environmental gradients and spatial genetic structure are not independent but partially overlap. Similar interactions between dispersal processes and species sorting have been described in numerous freshwater metacommunities, where environmental filtering acts upon organisms whose distributions are already constrained by historical and spatial processes (Cottenie, 2005; Heino et al., 2015; Leibold et al., 2004).

Consequently, our results support a view in which environmental filtering contributes to the distribution of Arcellinida lineages, but does so within a spatially structured landscape generated through patterns of connectivity and dispersal.

## Conclusions

Arcellinida communities in southern Spain exhibit strong compositional turnover, significant spatial genetic structure and only weak differentiation between river catchments. Although hydrographic boundaries explain a small component of variation, genetic connectivity clustering analyses reveal spatially structured assemblages that extend across catchment limits. Environmental filtering also contributes to community assembly, but much of its influence appears to operate within a landscape already structured by patterns of haplotype sharing and dispersal. Overall, our findings support a model in which dispersal limitation, historical contingency and environmental filtering jointly generate biodiversity patterns in Mediterranean freshwater ecosystems. By integrating community composition with network-based clustering analyses, this study demonstrates how population-genetic approaches can complement community ecology and provide new insights into the processes underlying microbial biogeography.

## CRediT authorship contribution statement

**Carmen Soler-Zamora**: Conceptualization, Data curation, Formal analysis, Investigation, Methodology, Project administration, Resources, Software, Visualization, Writing – original draft.

**María Martinez-Ríos**: Conceptualization, Methodology, Project administration, Resources, Software, Supervision, Validation, Visualization, Writing – original draft.

**Nura ElKhouri-Vidarte**: Methodology, Funding acquisition Writing – review & editing.

**Ángel García-Bodelón**: Writing – review & editing.

**Enrique Lara**: Conceptualization, Funding acquisition, Methodology, Supervision, Validation, Writing – original draft.

## Acknowledgements

Enrique Lara was supported by a grant from the Spanish Government (Program Generación de Conocimiento), grant number PID2021-128499NB-I00, 10.13039/501100011033, (MCIU/AEI/ FEDER, UE). Nura ElKhouri-Vidarte was supported by a grant IND2022/AMB-23616 awarded by the Community of Madrid within the program “Ayudas para la realización de DOCTORADOS INDUSTRIALES en la Comunidad de Madrid 2022”. The authors would like to thank the Aquatic Ecology Department at Eurofins Cavendish for their valuable support and collaboration throughout the fieldwork.

## Data availability

All data came for Soler-Zamora et al., 2026; raw DNA sequences are in GenBank BioProject PRJNA1454412 and on Zenodo (https://doi.org/10.5281/zenodo.23527315). All new data, models, code, statistical analyses and supplementary tables and figures used in this study can be found on Zenodo (https://doi.org/10.5281/zenodo.25124781).

---

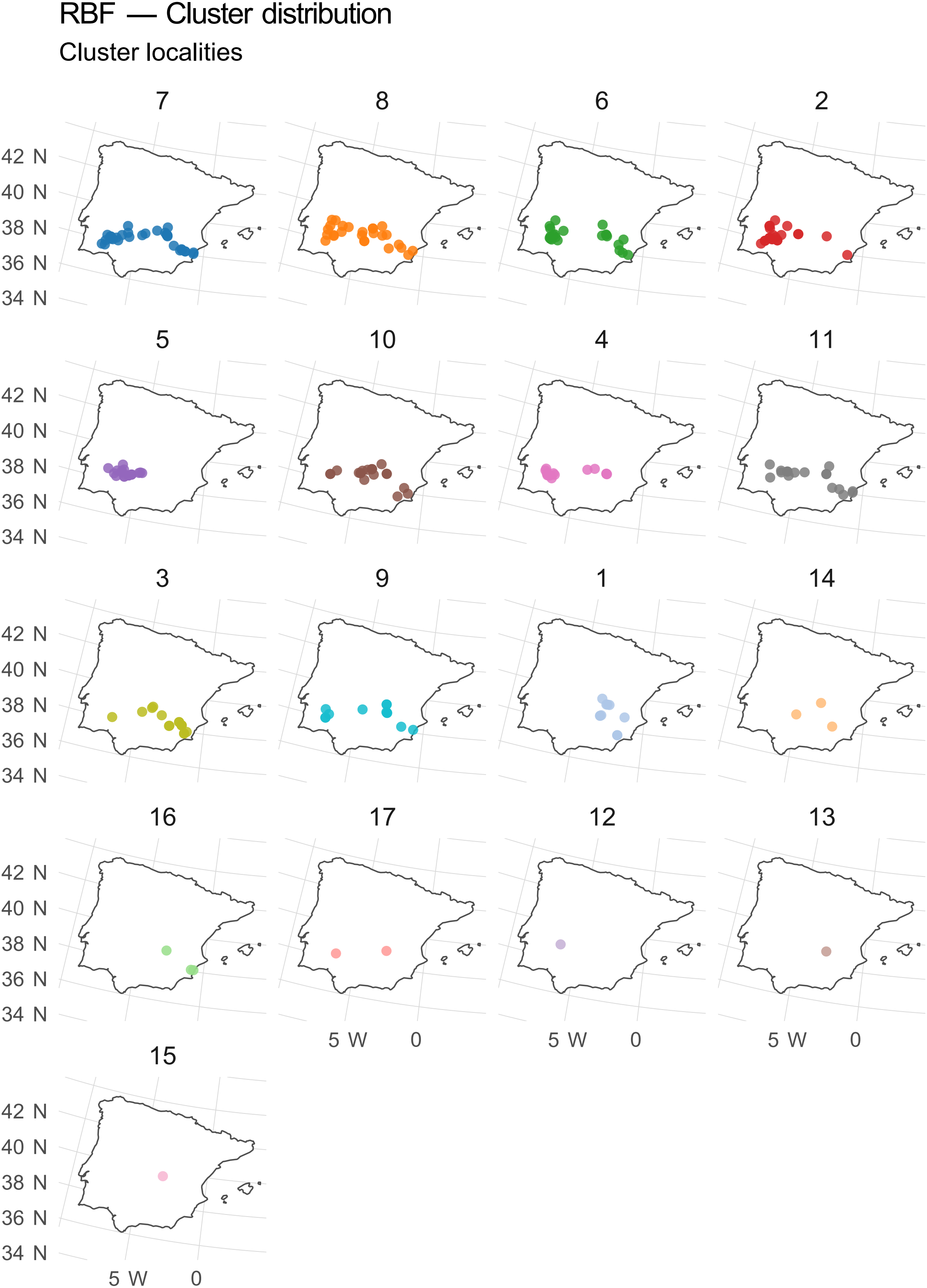

