## Supplementary material for "Haplotype network-based clustering uncovers spatially structured Arcellinida assemblages beyond hydrographic boundaries": Tables and supplementary tables

### *Tables and captions*

**Table 1**. Comparison of alpha diversity metrics between the two catchments (Guadiana and Segura). Results of Kruskal-Wallis tests are shown for richness, Shannon diversity, Faith's phylogenetic diversity (PD), evenness, and dominance. Pairwise differences were assessed using Dunn's and Nemenyi's post hoc tests, and p-values were adjusted using the Holm correction. Significant differences were detected for richness, phylogenetic diversity and evenness, whereas Shannon diversity and dominance did not differ between catchments.

| Index | KW $\chi^2$ | KW p | p.adj | p.format | p.holm | Dunn Z | Dunn p.adj | Nemenyi q | Nemenyi p |
|---|---|---|---|---|---|---|---|---|---|
| **Richness** | 8.558 | 0.003 | 0.014 | 0.003 | 0.014 | 2.925 | 0.003 | 4.136 | 0.003 |
| **Shannon** | 0.819 | 0.366 | 0.730 | 0.366 | 0.732 | 0.905 | 0.366 | 1.279 | 0.366 |
| **PD** | 4.441 | 0.035 | 0.110 | 0.035 | 0.106 | 2.107 | 0.035 | 2.980 | 0.035 |
| **Evenness** | 9.302 | 0.002 | 0.011 | 0.002 | 0.011 | -3.050 | 0.002 | 4.312 | 0.002 |
| **Dominance** | 0.479 | 0.489 | 0.730 | 0.489 | 0.732 | -0.692 | 0.489 | 0.979 | 0.489 |

**Table 2.** Performance and congruence of alternative network clustering approaches. For each method, modularity and the number of detected clusters are reported, together with pairwise Adjusted Rand Index (ARI) values comparing cluster assignments among methods. The RBF approach ($\sigma = 0.002$) showed high modularity and the greatest agreement with the inverse-distance clustering solution (ARI = 0.649), supporting its use for subsequent analyses.

| *Method* | *Modularity* | *N clusters* | *ARI* | | | |
|---|---|---|---|---|---|---|
| | | | ***Inverse*** | ***Connections*** | ***Linear*** | ***RBF*** |
| ***Inverse (1/d)*** | 0.668 | 22 | — | 0,333 | 0.397 | 0.649 |
| ***Connections*** | 0.664 | 9 | 0.333 | — | 0.611 | 0.342 |
| ***Linear*** | 0.571 | 11 | 0.397 | 0.611 | — | 0.433 |
| ***RBF ($\sigma$ = 0.002)*** | 0.603 | 17 | 0.649 | 0.342 | 0.433 | — |

**Table 3.** Spatial autocorrelation of the five most frequent genetic clusters identified by each edge-weighted schemes applied (inverse, number of connections, linear, and RBF). For each cluster, Moran's I, associated p-value, cluster frequency (Fq), and false discovery rate-corrected significance (qFDR) are reported.

| | **Moran I** | **Cluster** | | | | |
|---|---|---|---|---|---|---|
| | | **1** | **2** | **3** | **4** | **5** |
| **Inverse** | I | 0.217 | 0.11 | 0.188 | 0.168 | 0.214 |
| | p | 0 | 0.001 | 1.2e-07 | 2.9e-06 | 0 |
| | Fq | 10 | 20 | 15 | 46 | 23 |
| | q FDR | 2e-08 | 0.004 | 8.9e-07 | 1.6e-05 | 4e-08 |
| **Connections** | I | 0.112 | 0.121 | 0.198 | 0.171 | 0.244 |
| | p | 0.0011 | 4.5e-04 | 3e-08 | 2.5e-06 | 0 |
| | Fq | 32 | 31 | 14 | 82 | 16 |
| | q FDR | 0.002 | 0.001 | 1.2e-07 | 7.3e-06 | 0 |
| **Linear** | I | 0.135 | 0.056 | 0.198 | 0.094 | 0.226 |
| | p | 1e-04 | 0.056 | 0 | 0.005 | 0 |
| | Fq | 21 | 36 | 14 | 53 | 17 |
| | q FDR | 4e-04 | 0.088 | 1.5e-07 | 0.009 | 0 |
| **RBF** | I | 0.217 | 0.117 | 0.118 | 0.16 | 0.245 |
| | p | 0 | 6.5e-04 | 0.001 | 5.4e-06 | 0 |
| | Fq | 10 | 21 | 20 | 18 | 20 |
| | q FDR | 1e-08 | 0.002 | 0.002 | 2.9e-05 | 0 |

**Table 4**. Distribution of clusters across the Guadiana and Segura catchments under the inverse-distance, connections, linear, and RBF clustering approaches. Values indicate the percentage of localities assigned to each cluster occurring within each catchment.

| **Inverse** | | | **Connections** | | | **Linear** | | | **RBF** | | |
|---|---|---|---|---|---|---|---|---|---|---|---|
| **Cluster** | **Guadiana** | **Segura** | **Cluster** | **Guadiana** | **Segura** | **Cluster** | **Guadiana** | **Segura** | **Cluster** | **Guadiana** | **Segura** |
| **1** | 70 | 30 | 1 | 84.4 | 15.6 | 1 | 85.7 | 14.3 | 1 | 70 | 30 |
| **2** | 95 | 5 | 2 | 96.8 | 3.2 | 2 | 86.1 | 13.9 | 2 | 95.2 | 4.8 |
| **3** | 33.3 | 66.7 | 3 | 35.7 | 64.3 | 3 | 35.7 | 64.3 | 3 | 50 | 50 |
| **4** | 87 | 13 | 4 | 74.4 | 25.6 | 4 | 77.6 | 22.4 | 4 | 100 | 0 |
| **5** | 100 | 0 | 5 | 100 | 0 | 5 | 100 | 0 | 5 | 91.3 | 8.7 |
| **6** | 81.5 | 18.5 | 6 | 80 | 20 | 6 | 72.4 | 27.6 | 6 | 77.3 | 22.7 |
| **7** | 88.2 | 11.8 | 7 | 84.2 | 15.8 | 7 | 83.9 | 16.1 | 7 | 80 | 20 |
| **8** | 84.6 | 15.4 | 8 | 100 | 0 | 8 | 85.7 | 14.3 | 8 | 83.3 | 16.7 |
| **9** | 78.6 | 21.4 | 9 | 66.7 | 33.3 | 9 | 100 | 0 | 9 | 84.2 | 15.8 |
| **10** | 100 | 0 | - | - | - | 10 | 100 | 0 | 10 | 72.2 | 27.8 |
| **11** | 72.2 | 27.8 | - | - | - | 11 | 66.7 | 33.3 | 11 | 100 | 0 |
| **12** | 100 | 0 | - | - | - | - | - | - | 12 | 100 | 0 |
| **13** | 100 | 0 | - | - | - | - | - | - | 13 | 66.7 | 33.3 |
| **14** | 100 | 0 | - | - | - | - | - | - | 14 | 100 | 0 |
| **15** | 66.7 | 33.3 | - | - | - | - | - | - | 15 | 33.3 | 66.7 |
| **16** | 100 | 0 | - | - | - | - | - | - | 16 | 100 | 0 |

| | | | | | | | | | | | |
|---|---|---|---|---|---|---|---|---|---|---|---|
| **17** | 0 | 100 | - | - | - | - | - | - | - | - | - |
| **18** | 100 | 0 | - | - | - | - | - | - | - | - | - |
| **19** | 66.7 | 33.3 | - | - | - | - | - | - | - | - | - |
| **20** | 33.3 | 66.7 | - | - | - | - | - | - | - | - | - |
| **21** | 0 | 100 | - | - | - | - | - | - | - | - | - |
| **22** | 100 | 0 | - | - | - | - | - | - | - | - | - |

**Table 5**. PERMANOVA and pairwise post hoc tests assessing genetic differentiation among clusters inferred using four clustering approaches.

| **Cluster** | **PERMANOVA** | | | | **POST HOC** | | |
|---|---|---|---|---|---|---|---|
| | **Df** | $R^2$ | **F** | **p** | **N pairs** | **p holm < 0.05** | **$R^2$ range** |
| **Cluster_inv** | 19 | 0.338 | 5.61 | 0.001 | 190 | 0 | 0.01–1.00 |
| **Cluster_cnt** | 8 | 0.337 | 13.99 | 0.001 | 36 | 35 | 0.07–0.56 |
| **Cluster_linear** | 9 | 0.373 | 14.46 | 0.001 | 45 | 34 | 0.04–0.56 |
| **Cluster_rbf** | 13 | 0.303 | 7.20 | 0.001 | 91 | 0 | 0.02–0.50 |

**Table 6.** Environmental variables significantly associated with phylogenetic beta diversity based on univariate PERMANOVA analyses using unweighted UniFrac distances ($p < 0.05$).

| **Variable** | $R^2$ | **p** |
|---|---|---|
| **Urban.Agric** | 0.018 | 0.002 |
| **Forest** | 0.013 | 0.005 |
| **lgd** | 0.013 | 0.007 |
| **silt** | 0.012 | 0.01 |
| **hurs** | 0.011 | 0.01 |
| **sfcWind** | 0.012 | 0.013 |
| **bio18** | 0.013 | 0.014 |
| **ganad** | 0.01 | 0.019 |
| **pet** | 0.011 | 0.022 |
| **soc** | 0.01 | 0.038 |

**Table 7**. Environmental variables significantly associated with phylogenetic beta diversity after accounting for cluster membership, based on PERMANOVA analyses using unweighted UniFrac distances ($p < 0.05$).

| Cluster | Variable | $R^2$ univariante | $R^2$ marginal \| cluster | p marginal |
| --- | --- | --- | --- | --- |
| **Cluster_inv** | lgd | 0.013 | 0.0071 | 0.039 |
| | Forest | 0.013 | 0.007 | 0.044 |
| | ganad | 0.01 | 0.0062 | 0.048 |
| **Cluster_cnt** | Forest | 0.013 | 0.0069 | 0.024 |
| | lgd | 0.013 | 0.0065 | 0.029 |
| | ganad | 0.01 | 0.0066 | 0.029 |
| **Cluster_linear** | lgd | 0.013 | 0.0078 | 0.018 |
| | ganad | 0.01 | 0.0068 | 0.024 |
| | Forest | 0.013 | 0.0067 | 0.038 |
| **Cluster_rbf** | lgd | 0.013 | 0.0092 | 0.01 |
| | silt | 0.012 | 0.0081 | 0.022 |
| | Forest | 0.013 | 0.0069 | 0.039 |

**Table 8**. Marginal effects of cluster membership and environmental variables on phylogenetic beta diversity based on multiple PERMANOVA models using unweighted UniFrac distances.

| Cluster model | Term | $R^2$ marginal | p |
| --- | --- | --- | --- |
| **All clusters’ models** | The own cluster | 0.264–0.322 | 0.001 |
| **Cluster_inv** | Hurs | 0.0059 | 0.06 |
| **Cluster_rbf** | Hurs | 0.0058 | 0.082 |
| **Rest** | — | ≤ 0.004 | > 0.20 |

**Table 9**. Variance partitioning of phylogenetic beta diversity between environmental variables and genetic clusters using unweighted UniFrac distances.

| Cluster | $R^2$ evironment | $R^2$ cluster | $R^2$ shared | Residual |
| --- | --- | --- | --- | --- |
| **Cluster_inv** | 0.013 | 0.247 | 0.03 | 0.709 |
| **Cluster_cnt** | 0.005 | 0.274 | 0.039 | 0.682 |
| **Cluster_linear** | 0.007 | 0.319 | 0.037 | 0.647 |
| **Cluster_rbf** | 0.016 | 0.233 | 0.028 | 0.723 |

**Table 10**. Variance partitioning of phylogenetic beta diversity between environmental variables and catchment identity using unweighted UniFrac distances.

| | $R^2$ | $R^2$ shared | Residual |
| --- | --- | --- | --- |
| **Environment** | 0.029 | 0.014 | 0.953 |
| **Catchment** | 0.004 | 0.014 | — |

### ***Supplementary tables and captions***

**Table S1.** Localities sampled, with information of the habitat. Percentage of reads taxonomically classified as Arcellinida, with respect to the total number of reads of the sample, and the identifier and number of the OTUs taxonomically classified as Arcellinida per sample.

**Table S2**. Complete Moran's I analysis for all clusters identified (C) under the inverse-distance, connections, linear, and RBF clustering approaches.

| | Inverse | | | | Connections | | | | Linear | | | | RBF | | | |
|---|---|---|---|---|---|---|---|---|---|---|---|---|---|---|---|---|
| **C** | **I** | **p** | **Fq** | **q FDR** | **I** | **P** | **Fq** | **q FDR** | **I** | **p** | **Fq** | **q FDR** | **I** | **p** | **Fq** | **q FDR** |
| **1** | 0.217 | 0 | 10 | 2e-08 | 0.112 | 0.0011 | 32 | 0.002 | 0.135 | 1e-04 | 21 | 4e-04 | 0.217 | 0 | 10 | 1e-08 |
| **2** | 0.11 | 0.001 | 20 | 0.004 | 0.121 | 4.5e-04 | 31 | 0.001 | 0.056 | 0.056 | 36 | 0.088 | 0.117 | 6.5e-04 | 21 | 0.002 |
| **3** | 0.188 | 1.2e-07 | 15 | 8.9e-07 | 0.198 | 3e-08 | 14 | 1.2e-07 | 0.198 | 0 | 14 | 1.5e-07 | 0.118 | 0.001 | 20 | 0.002 |
| **4** | 0.168 | 2.9e-06 | 46 | 1.6e-05 | 0.171 | 2.5e-06 | 82 | 7.3e-06 | 0.094 | 0.005 | 53 | 0.009 | 0.16 | 5.4e-06 | 18 | 2.9e-05 |
| **5** | 0.214 | 0 | 23 | 4e-08 | 0.244 | 0 | 16 | 0 | 0.226 | 0 | 17 | 0 | 0.245 | 0 | 20 | 0 |
| **6** | 0.014 | 0.313 | 27 | 0.469 | -0.034 | 0.784 | 25 | 0.784 | -0.042 | 0.843 | 25 | 0.843 | -0.047 | 0.871 | 22 | 0.871 |
| **7** | 0.12 | 4.5e-04 | 17 | 0.002 | 0.095 | 0.004 | 19 | 0.005 | 0.045 | 0.095 | 31 | 0.122 | 0.017 | 0.287 | 40 | 0.406 |
| **8** | 0.013 | 0.319 | 13 | 0.469 | 0.095 | 0.003 | 10 | 0.005 | 0.096 | 0.004 | 21 | 0.009 | -0.029 | 0.743 | 26 | 0.789 |
| **9** | -0.028 | 0.741 | 14 | 0.741 | -0.01 | 0.567 | 3 | 0.637 | -0.002 | 0.1 | 1 | 0.122 | 0.024 | 0.219 | 12 | 0.339 |
| **10** | 0.082 | 0.005 | 4 | 0.0139 | - | - | - | - | 0.095 | 0.003 | 10 | 0.009 | 0.088 | 0.007 | 19 | 0.019 |
| **11** | 0.041 | 0.114 | 18 | 0.208 | - | - | - | - | -0.01 | 0.567 | 3 | 0.623 | 0.041 | 0.114 | 18 | 0.214 |
| **12** | 0.05 | 0.042 | 3 | 0.092 | - | - | - | - | - | - | - | - | -0.002 | 0.1 | 1 | 0.213 |
| **13** | -0.002 | 0.1 | 1 | 0.2 | - | - | - | - | - | - | - | - | -0.003 | 0.197 | 1 | 0.334 |
| **14** | -0.007 | 0.534 | 3 | 0.634 | - | - | - | - | - | - | - | - | -0.01 | 0.567 | 3 | 0.642 |
| **15** | -0.014 | 0.62 | 3 | 0.649 | - | - | - | - | - | - | - | - | -0.004 | 0.5 | 1 | 0.642 |
| **16** | -0.003 | 0.197 | 1 | 0.333 | - | - | - | - | - | - | - | - | 0.055 | 0.029 | 3 | 0.071 |
| **17** | 0.088 | 3.7e-04 | 2 | 0.002 | - | - | - | - | - | - | - | - | -0.009 | 0.564 | 2 | 0.642 |
| **18** | -0.007 | 0.538 | 2 | 0.634 | - | - | - | - | - | - | - | - | - | - | - | - |
| **19** | -0.01 | 0.567 | 3 | 0.634 | - | - | - | - | - | - | - | - | - | - | - | - |
| **20** | 0.055 | 0.029 | 3 | 0.071 | - | - | - | - | - | - | - | - | - | - | - | - |
| **21** | -0.01 | 0.576 | 2 | 0.634 | - | - | - | - | - | - | - | - | - | - | - | - |
| **22** | -0.009 | 0.564 | 2 | 0.634 | - | - | - | - | - | - | - | - | - | - | - | - |

**Table S3**. Pairwise PERMANOVA comparisons of phylogenetic beta diversity (unweighted UniFrac) among the 13 levels of the RBF clustering.

| Group 1 | Group 2 | Df | SumOfSqs | $R^2$ | F | p-value | p-adjusted (Holm) |
|---|---|---|---|---|---|---|---|
| **1** | 4 | 1 | 0.188 | 0.393 | 3.23 | 0.011 | 0.091 |
| **1** | 2 | 1 | 0.235 | 0.290 | 2.04 | 0.012 | 0.091 |
| **1** | 7 | 1 | 0.161 | 0.160 | 0.95 | 0.013 | 0.091 |
| **1** | 3 | 1 | 0.305 | 0.433 | 3.82 | 0.015 | 0.091 |
| **1** | 6 | 1 | 0.235 | 0.401 | 3.35 | 0.015 | 0.091 |
| **1** | 8 | 1 | 0.161 | 0.228 | 1.48 | 0.016 | 0.091 |
| **1** | 5 | 1 | 0.098 | 0.075 | 0.41 | 0.034 | 0.912 |
| **1** | 10 | 1 | 0.174 | 0.303 | 2.17 | 0.037 | 0.091 |
| **1** | 9 | 1 | 0.195 | 0.261 | 1.77 | 0.052 | 0.091 |
| **1** | 11 | 1 | 0.095 | 0.145 | 0.85 | 0.077 | 0.234 |
| **1** | 14 | 1 | 0.503 | 0.502 | 5.04 | 0.182 | 0.200 |
| **1** | 16 | 1 | 0.289 | 0.289 | 2.04 | 0.293 | 0.396 |
| **1** | 17 | 1 | 0.285 | 0.285 | 1.99 | 0.895 | 1.000 |
| **2** | 7 | 1 | 0.220 | 0.129 | 1.33 | 0.010 | 0.910 |
| **2** | 3 | 1 | 0.226 | 0.259 | 1.75 | 0.016 | 0.091 |
| **2** | 4 | 1 | 0.199 | 0.215 | 1.37 | 0.016 | 0.091 |
| **2** | 5 | 1 | 0.233 | 0.320 | 2.35 | 0.024 | 0.210 |
| **2** | 6 | 1 | 0.180 | 0.243 | 1.60 | 0.025 | 0.210 |
| **2** | 8 | 1 | 0.135 | 0.140 | 0.81 | 0.029 | 0.210 |
| **2** | 9 | 1 | 0.129 | 0.135 | 0.78 | 0.062 | 0.091 |
| **2** | 14 | 1 | 0.212 | 0.144 | 0.84 | 0.220 | 0.182 |
| **2** | 16 | 1 | 0.135 | 0.135 | 0.78 | 0.345 | 0.182 |
| **3** | 5 | 1 | 0.233 | 0.446 | 4.03 | 0.012 | 0.091 |
| **3** | 4 | 1 | 0.279 | 0.293 | 2.07 | 0.022 | 0.550 |
| **3** | 8 | 1 | 0.172 | 0.176 | 1.07 | 0.032 | 0.242 |
| **3** | 6 | 1 | 0.170 | 0.268 | 1.83 | 0.040 | 0.210 |
| **3** | 7 | 1 | 0.119 | 0.170 | 1.03 | 0.059 | 0.091 |
| **3** | 9 | 1 | 0.152 | 0.177 | 1.08 | 0.092 | 0.091 |
| **3** | 14 | 1 | 0.282 | 0.237 | 1.56 | 0.288 | 0.182 |
| **3** | 16 | 1 | 0.276 | 0.276 | 1.90 | 0.515 | 0.182 |
| **3** | 17 | 1 | 0.158 | 0.158 | 0.95 | 0.772 | 0.819 |
| **3** | 11 | 1 | 0.246 | 0.246 | 1.63 | 0.982 | 0.091 |
| **4** | 5 | 1 | 0.257 | 0.411 | 3.49 | 0.014 | 0.091 |
| **4** | 8 | 1 | 0.121 | 0.165 | 1.00 | 0.039 | 0.091 |
| **4** | 7 | 1 | 0.062 | 0.042 | 0.22 | 0.049 | 0.696 |
| **4** | 6 | 1 | 0.053 | 0.079 | 0.41 | 0.067 | 0.637 |
| **4** | 9 | 1 | 0.078 | 0.120 | 0.68 | 0.125 | 0.546 |
| **4** | 14 | 1 | 0.272 | 0.128 | 0.73 | 0.196 | 0.512 |

| | | | | | | | |
|---|---|---|---|---|---|---|---|
| **5** | 7 | 1 | 0.148 | 0.221 | 1.42 | 0.014 | 0.091 |
| **5** | 6 | 1 | 0.218 | 0.430 | 3.77 | 0.031 | 0.182 |
| **5** | 8 | 1 | 0.154 | 0.266 | 1.81 | 0.053 | 0.091 |
| **5** | 9 | 1 | 0.138 | 0.261 | 1.77 | 0.072 | 0.091 |
| **5** | 14 | 1 | 0.276 | 0.333 | 2.50 | 0.243 | 0.091 |
| **6** | 8 | 1 | 0.137 | 0.155 | 0.92 | 0.022 | 0.620 |
| **6** | 9 | 1 | 0.108 | 0.129 | 0.74 | 0.096 | 0.091 |
| **6** | 14 | 1 | 0.138 | 0.086 | 0.47 | 0.207 | 1.000 |
| **6** | 16 | 1 | 0.096 | 0.096 | 0.54 | 0.487 | 1.000 |
| **7** | 8 | 1 | 0.082 | 0.088 | 0.48 | 0.019 | 0.512 |
| **8** | 14 | 1 | 0.072 | 0.083 | 0.45 | 0.252 | 1.000 |
| **8** | 16 | 1 | 0.077 | 0.077 | 0.43 | 0.587 | 1.000 |
| **10** | 4 | 1 | 0.174 | 0.205 | 1.29 | 0.015 | 0.091 |
| **10** | 11 | 1 | 0.155 | 0.168 | 1.01 | 0.021 | 0.540 |
| **10** | 2 | 1 | 0.146 | 0.136 | 0.79 | 0.036 | 0.210 |
| **10** | 5 | 1 | 0.171 | 0.347 | 2.65 | 0.041 | 0.091 |
| **10** | 6 | 1 | 0.117 | 0.191 | 1.18 | 0.042 | 0.091 |
| **10** | 3 | 1 | 0.081 | 0.074 | 0.40 | 0.068 | 1.000 |
| **10** | 7 | 1 | 0.091 | 0.116 | 0.65 | 0.078 | 0.091 |
| **10** | 8 | 1 | 0.080 | 0.092 | 0.51 | 0.080 | 0.091 |
| **10** | 9 | 1 | 0.065 | 0.086 | 0.47 | 0.163 | 0.455 |
| **10** | 14 | 1 | 0.102 | 0.127 | 0.73 | 0.213 | 0.546 |
| **10** | 16 | 1 | 0.062 | 0.144 | 0.81 | 0.379 | 0.234 |
| **10** | 17 | 1 | 0.080 | 0.080 | 0.44 | 0.883 | 1.000 |
| **11** | 3 | 1 | 0.153 | 0.246 | 1.63 | 0.027 | 0.210 |
| **11** | 2 | 1 | 0.146 | 0.178 | 1.08 | 0.044 | 0.091 |
| **11** | 4 | 1 | 0.123 | 0.155 | 0.92 | 0.045 | 0.091 |
| **11** | 5 | 1 | 0.143 | 0.161 | 0.96 | 0.046 | 0.091 |
| **11** | 6 | 1 | 0.107 | 0.148 | 0.87 | 0.047 | 0.091 |
| **11** | 8 | 1 | 0.102 | 0.111 | 0.62 | 0.055 | 0.182 |
| **11** | 7 | 1 | 0.042 | 0.056 | 0.30 | 0.168 | 1.000 |
| **11** | 9 | 1 | 0.071 | 0.092 | 0.52 | 0.186 | 0.624 |
| **11** | 14 | 1 | 0.132 | 0.132 | 0.74 | 0.388 | 0.912 |
| **11** | 16 | 1 | 0.052 | 0.052 | 0.28 | 0.452 | 1.000 |
| **11** | 17 | 1 | 0.048 | 0.048 | 0.26 | 0.826 | 1.000 |
| **14** | 7 | 1 | 0.043 | 0.039 | 0.20 | 0.299 | 1.000 |
| **14** | 9 | 1 | 0.150 | 0.150 | 0.85 | 0.365 | 1.000 |
| **14** | 16 | 1 | 0.450 | 0.450 | 4.10 | 0.526 | 1.000 |
| **14** | 17 | 1 | 0.389 | 0.389 | 3.18 | 0.631 | 1.000 |
| **16** | 4 | 1 | 0.107 | 0.107 | 0.60 | 0.331 | 1.000 |
| **16** | 5 | 1 | 0.175 | 0.175 | 1.06 | 0.353 | 0.156 |
| **16** | 17 | 1 | 0.320 | 0.320 | 2.36 | 0.633 | 1.000 |

| | | | | | | | |
|---|---|---|---|---|---|---|---|
| **17** | 2 | 1 | 0.077 | 0.077 | 0.43 | 0.672 | 1.000 |
| **17** | 4 | 1 | 0.057 | 0.057 | 0.31 | 0.701 | 1.000 |
| **17** | 7 | 1 | 0.017 | 0.017 | 0.08 | 0.732 | 1.000 |
| **17** | 8 | 1 | 0.048 | 0.048 | 0.26 | 0.752 | 1.000 |
| **17** | 9 | 1 | 0.091 | 0.091 | 0.50 | 0.761 | 1.000 |
| **17** | 5 | 1 | 0.162 | 0.162 | 0.96 | 0.795 | 0.396 |
| **17** | 6 | 1 | 0.043 | 0.043 | 0.24 | 0.871 | 1.000 |

**Table S4**. Univariate PERMANOVA of all environmental variables on unweighted UniFrac distances.

| Variable | Df | $R^2$ | F | p-value |
|---|---|---|---|---|
| **Urban.Agric** | 1 | 0.0178 | 4.12 | 0.002 |
| **Forest** | 1 | 0.0135 | 3.10 | 0.005 |
| **lgd** | 1 | 0.0128 | 2.95 | 0.007 |
| **silt** | 1 | 0.0120 | 2.77 | 0.010 |
| **hurs** | 1 | 0.0115 | 2.64 | 0.010 |
| **sfcWind** | 1 | 0.0122 | 2.80 | 0.013 |
| **bio18** | 1 | 0.0126 | 2.90 | 0.014 |
| **ganad** | 1 | 0.0103 | 2.36 | 0.019 |
| **pet** | 1 | 0.0107 | 2.45 | 0.022 |
| **soc** | 1 | 0.0098 | 2.24 | 0.038 |
| **O2** | 1 | 0.0079 | 1.80 | 0.080 |
| **pob** | 1 | 0.0076 | 1.74 | 0.085 |
| **bdod** | 1 | 0.0076 | 1.74 | 0.087 |
| **COND20** | 1 | 0.0073 | 1.67 | 0.097 |
| **agric** | 1 | 0.0069 | 1.59 | 0.122 |
| **PH** | 1 | 0.0065 | 1.48 | 0.126 |
| **cfvo** | 1 | 0.0068 | 1.56 | 0.126 |
| **Natural.open** | 1 | 0.0066 | 1.52 | 0.129 |
| **T** | 1 | 0.0068 | 1.55 | 0.142 |
| **bio5** | 1 | 0.0063 | 1.45 | 0.173 |
| **ocs** | 1 | 0.0059 | 1.34 | 0.194 |
| **cec** | 1 | 0.0052 | 1.19 | 0.264 |
| **rsds** | 1 | 0.0049 | 1.13 | 0.312 |
| **bio14** | 1 | 0.0047 | 1.07 | 0.387 |
| **bio2** | 1 | 0.0043 | 0.98 | 0.428 |
| **Water.related** | 1 | 0.0034 | 0.77 | 0.619 |
